# Membrane topology directs a single protein into alternative ERAD routes

**DOI:** 10.64898/2026.12.02.770806

**Authors:** Leticia Lemus, Pedro Carvalho

**Author notes:** **Correspondence:** Leticia Lemus, PhD, Department of Genetics, University of Seville, Av. Reina Mercedes, 6. 41012 Seville, Spain.,; Pedro Carvalho, PhD, Sir William Dunn School of Pathology, University of Oxford, South Parks Road, Oxford, OX1 3RE, UK.

## Abstract

Endoplasmic reticulum-associated degradation (ERAD) eliminates proteins from the ER lumen and membrane through multiple ubiquitin ligase complexes. How substrates are assigned to particular complexes remains largely unresolved. The human α/β-hydrolase ABHD2 is a single-pass membrane protein with a large C-terminal domain that is degraded by MARCHF6 in mammalian cells. Here, we show that, when expressed in budding yeast, ABHD2 is degraded by ERAD independently of Doa10, the MARCHF6 orthologue, and instead requires both the Hrd1 and Asi complexes. This dual requirement reflects the adoption of two alternative membrane orientations: an N_exo_/C_cyt_ population targeted by Asi and an N_cyt_/C_exo_ population targeted by Hrd1. Altering the charges flanking its transmembrane domain to favour the N_cyt_/C_exo_ orientation abolished the requirement for Asi and rendered degradation strictly Hrd1-dependent. These findings identify membrane topology as a determinant of ERAD pathway choice and demonstrate that distinct ERAD machineries can eliminate alternative topological populations of a single protein.

## Introduction

Membrane proteins must insert into the endoplasmic reticulum (ER) membrane with the correct orientation to fold, assemble and function properly. Their topology is influenced by several features, most notably the distribution of charged residues flanking transmembrane domains (TMDs), as described by the positive-inside rule (von Heijne, 1989; Hartmann et al., 1989; Nilsson and von Heijne, 1990; Rapoport et al., 2004). Because these topogenic signals are distributed and sometimes weak, proteins with little charge asymmetry across a TMD or those that rely on additional topogenic factors can insert in more than one orientation, generating mixed topological populations (Neve and Ingelman-Sundberg, 2000; Kim et al., 2001; Sebag and Hinkle, 2007). How cells recognize and eliminate proteins that adopt alternative membrane orientations remains poorly understood.

The folding and assembly of membrane proteins are monitored by ER protein quality-control systems. Proteins that fail to fold or assemble correctly are commonly targeted for proteasomal degradation through ER-associated degradation (ERAD) (Krshnan et al., 2022). In this process, substrates are recognized at the ER, ubiquitinated, and extracted from the membrane by the AAA+ ATPase Cdc48, known as p97 or VCP in mammals, before being delivered to the proteasome (Ye et al., 2001; Carvalho et al., 2006). ERAD therefore faces the challenge of recognizing structurally diverse substrates displaying degradation signals in the ER lumen, within the membrane or in the cytosol.

In budding yeast, substrate recognition is organized around three principal ER-resident ubiquitin ligase complexes. The Hrd1 complex targets proteins carrying defective luminal domains, classified as ERAD-L substrates, as well as a subset of proteins with aberrant membrane domains, or ERAD-M substrates. Recognition of ERAD-L substrates can involve the luminal factors Hrd3 and Yos9, together with N-glycan processing or protein O-mannosylation (Bays et al., 2001; Carvalho et al., 2006; Denic et al., 2006; Gauss et al., 2006; Xu et al., 2013; Lemus et al., 2026; Lemus and Goder, 2026). The Doa10 complex primarily recognizes cytosolic degrons (ERAD-C), but can also target ERAD-M degrons (Swanson et al., 2001; Ravid et al., 2006; Habeck et al., 2015; Schmidt et al., 2020; Wu et al., 2024). The Asi complex, composed of Asi1, Asi2 and Asi3, is concentrated at the inner nuclear membrane and targets misfolded, mislocalized or unassembled membrane proteins (Foresti et al., 2014; Khmelinskii et al., 2014; Natarajan et al., 2020).

Although considerable progress has been made in understanding the recognition of luminal and cytosolic ERAD substrates, the principles governing the assignment of membrane proteins to different ERAD machinery remain less clear. All three yeast ERAD complexes can recognize ERAD-M substrates, suggesting that they detect distinct features or act in different membrane environments. Recent structural and biochemical studies identified a lipid-filled cavity and adjacent lateral tunnel in Doa10 that can interact with hydrophobic or amphipathic degrons before substrate ubiquitination (Wu et al., 2024). Hrd1 and Asi can also recognize features within substrate TMDs, but their respective recognition mechanisms remain incompletely understood (Sergejevs and Carvalho, 2025).

Membrane topology represents a potentially important determinant of ERAD pathway selection. The orientation of a membrane protein dictates whether a potential degradation signal is exposed to the cytosol, the ER lumen or the membrane interior, and should therefore influence which ERAD machinery can recognize it. This relationship has rarely been tested directly, in part because most characterized ERAD substrates adopt a single, well-defined topology.

The human α/β-hydrolase domain-containing protein 2 (ABHD2) provides an opportunity to address this question. ABHD2 is a short-lived, single-pass membrane protein that was recently identified as a substrate of the mammalian ERAD ubiquitin ligase MARCHF6 with its degradation depending on membrane lipid composition and on the auxiliary membrane protein TXNDC15 (Nguyen et al., 2026; Liu et al., 2026). ABHD2 is highly expressed in sperm cells and was proposed to hydrolyse plasma-membrane lipids during sperm activation, although this function has recently been challenged (Miller et al., 2016; Edwards et al., 2026). The protein contains a single TMD close to its N-terminus and a large C-terminal hydrolase domain. Based on its functional properties, ABHD2 has been assumed to adopt an N_cyt_/C_exo_ topology, with its N-terminus facing the cytosol and its C-terminal domain located in the ER lumen (Miller et al., 2016; Nguyen et al., 2026; Liu et al., 2026). In contrast, genome-wide computational predictions of membrane protein topology suggest that ABHD2 adopts the opposite orientation (N_exo_/C_cyt_) (Wu and Hegde, 2026). However, its membrane topology has not yet been experimentally validated.

Here, we expressed human ABHD2 in the budding yeast *Saccharomyces cerevisiae* to investigate how a single-pass membrane protein with a large soluble domain is recognized by ERAD. Unexpectedly, ABHD2 degradation was independent of Doa10, the yeast orthologue of MARCHF6, and instead required both the Hrd1 and Asi complexes. We find that ABHD2 adopts two alternative membrane topologies in the yeast ER: an N_cyt_/C_exo_ population targeted by Hrd1 and an N_exo_/C_cyt_ population targeted by the Asi complex. Altering the charge distribution around the ABHD2 TMD to favour the N_cyt_/C_exo_ topology redirected its degradation exclusively to Hrd1. These findings establish membrane topology as a determinant of ERAD pathway choice and show that distinct ERAD machineries can independently eliminate alternative topological populations of a single polypeptide.

## Results

### ABHD2 is a substrate for ERAD and depends on Hrd1 and Asi1 but not on Doa10 for degradation

Human ABHD2 was subcloned into a yeast expression vector under the control of the constitutive *TDH3* promoter. To facilitate detection, a C-terminal 3×FLAG tag was appended to ABHD2. To assess its expression, stability and dependence on ERAD, we monitored protein degradation *in vivo* by blocking protein synthesis with cycloheximide (CHX), followed by Western blotting (WB) analysis of FLAG-tagged ABHD2 in the absence or presence of the proteasome inhibitor MG132. To avoid MG132 efflux, the experiment was done in the *pdr5Δ* background. ABHD2 was slowly degraded, with an estimated half-life of approximately 120 min (Fig. 1A, lanes 1-3). Its degradation was blocked by MG132, indicating that ABHD2 is degraded by the proteasome (Figs. 1A, lanes 4-6, and B). Next, we analyzed which ERAD complex targets ABHD2 for degradation. Expression in single deletion mutants that inactivate each of the three yeast ERAD complexes revealed distinct phenotypes. First, ABHD2 does not appear to be routed to the Doa10 complex, since its degradation kinetics were unaffected in *doa10Δ* cells compared to control cells (Fig. 1C, compare lanes 1-4 with 9-12, and D). Deletion of *HRD1* produced a mild stabilization of ABHD2, which can be attributed mostly to the appearance of an additional higher-molecular-weight (MW) band (Fig. 1C, compare lanes 1-4 with 5-8, asterisk, and D). Finally, deletion of Asi1 produced a pronounced protein stabilization but did not generate an additional band with higher MW (Fig. 1C, compare lanes 1-4 with 13-16, and D). Together, these data indicate that, unlike in mammalian cells, where ABHD2 is degraded in a MARCHF6-dependent manner, it is not routed to the orthologous Doa10 complex in yeast. Instead, the ERAD of ABHD2 depends on Hrd1 and Asi1.

**Figure 1.**
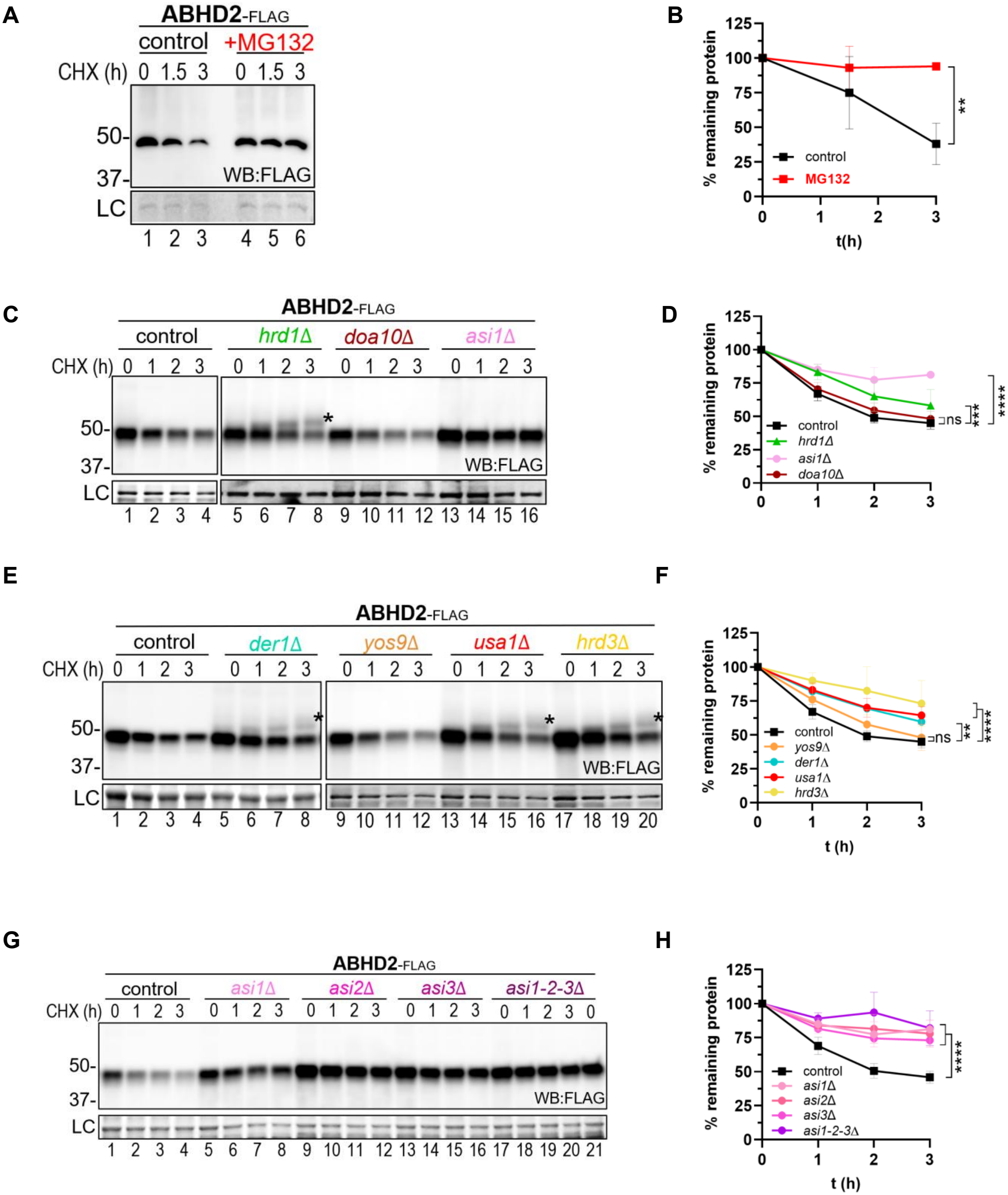
ABHD2 is a substrate for ERAD and depends on Hrd1 and Asi1 but not on Doa10 for degradation. (**A**) Cells with *PDR5* deleted were transformed with a plasmid encoding FLAG-tagged ABHD2 and subjected to cycloheximide (CHX) shut-off experiments in absence or presence of the proteasomal inhibitor MG132. Cells were lysed at indicated time points after application of CHX, and remaining ABHD2-FLAG was measured by SDS-PAGE and Western blotting (WB) with antibodies against FLAG. Membrane staining with Ponceau served as loading control (LC). (**B**) Quantification of results from the experiment shown in (A). (**C**) Control cells and cells carrying the indicated deletions of genes encoding central components of each of the three ERAD complexes were transformed with a plasmid encoding FLAG-tagged ABHD2 and subjected to CHX shut-off experiments, as described in (A). The asterisk indicates the accumulation of ABHD2 with increased molecular weight (MW). (**D**) Quantification of results from the experiments shown in (C). (**E**) Control cells and cells carrying deletions of genes encoding Hrd1 complex components were transformed with a plasmid encoding FLAG-tagged ABHD2 and subjected to CHX shut-off experiments, as described in (A). The asterisks indicate the accumulation of ABHD2 with increased MW. (**F**) Quantification of results from the experiments shown in (E). (**G**) Control cells and cells carrying the indicated single or combined deletions of genes encoding components of the Asi complex were transformed with a plasmid encoding FLAG-tagged ABHD2 and subjected to CHX shut-off experiments, as described in (A). (**H**) Quantifications of results from the experiments shown in (G). Data information: Number of experiments (n) signifies biological replicates. Error bars in graphs represent standard deviation from mean. Statistical significance for all experiments involving degradation rates was calculated using two-way ANOVA (alpha = 0.05) with Šidák’s correction for multiple comparisons, obtaining the following p-values. (B): control: n=3, MG132: n=2, p_control, MG132_=0,0087; (D): control: n=8, *hrd1Δ*: n=5, *doa10Δ*: n=5, *asi1Δ*: n=5, p_control, *hrd1Δ*_=0,0002, p_control, *doa10*_=0,9958, p_control, *asi1Δ*_=<0,0001; (F): control: n=8, *der1Δ*: n=2, *yos9Δ*: n=3, *usa1Δ*: n=3, *hrd3Δ*: n=2, p_control, *yos9Δ*_*=* 0,9043, p_control, *der1Δ*_=0,0023, p_control, *usa1Δ*_ <0.0001; p_control, *hrd3Δ*_<0.0001; (H): control: n=8, *asi1Δ*: n=5, *asi2Δ*: n=2, *asi3Δ*: n=2, *asi1-2-3Δ*: n=2, p_control, *asi1Δ*_<0.0001, p_control, *asi2Δ*_<0.0001, p_control, *asi3Δ*_<0.0001, p_control, *asi1-2-3Δ*_<0.0001; n.s.=not significant; **=p<0.01; ***=p<0.001; ****=p<0.0001.

To test whether Hrd1-dependent degradation of ABHD2 relies on the canonical Hrd1 complex, we measured degradation in cells lacking its individual subunits (Hrd1, Hrd3, Usa1, Der1 and Yos9) (Carvalho et al., 2006; Denic et al., 2006). The individual mutants *der1Δ*, *usa1Δ*, and *hrd3Δ* stabilized ABHD2 and produced an additional band with higher MW, similar to what is seen with *hrd1Δ* cells (Figs. 1E and F). Interestingly, the *yos9Δ* mutant did not produce either phenotype (Fig. 1E, lanes 9-12, and F). Next, we asked whether all Asi complex components (Asi1, Asi2 and Asi3) are required for Asi-dependent degradation. Deletion of each Asi component individually or in conjunction phenocopied the results obtained with *asi1Δ* cells (Figs. 1G and H). Together, these data indicate that ABHD2 degradation in yeast involves both the canonical Hrd1 and Asi complexes, but is independent of Doa10. Notably, although the Hrd1 complex contributes to ABHD2 degradation, this process does not require the Hrd1-associated lectin Yos9.

### Hrd1- and Asi-dependent ERAD degrade ABHD2 with different membrane topologies

Next, we addressed whether the Hrd1 and Asi complexes cooperate for the degradation of ABHD2 or whether they independently degrade different fractions of the protein. To this end, we compared the phenotypes and degradation kinetics of the single deletion mutants with those of the double deletion mutant. The double deletion mutant *hrd1Δasi1Δ* displayed an additive phenotype: a stabilized band with lower MW, indicative of a block in Asi-mediated degradation, and the appearance of a band with higher MW, indicative of a block in Hrd1-mediated degradation (Fig. 2A, compare lanes 5-12 with lanes 13-16, and B). These results indicate that distinct fractions of ABHD2 are routed to different degradation pathways.

**Figure 2.**
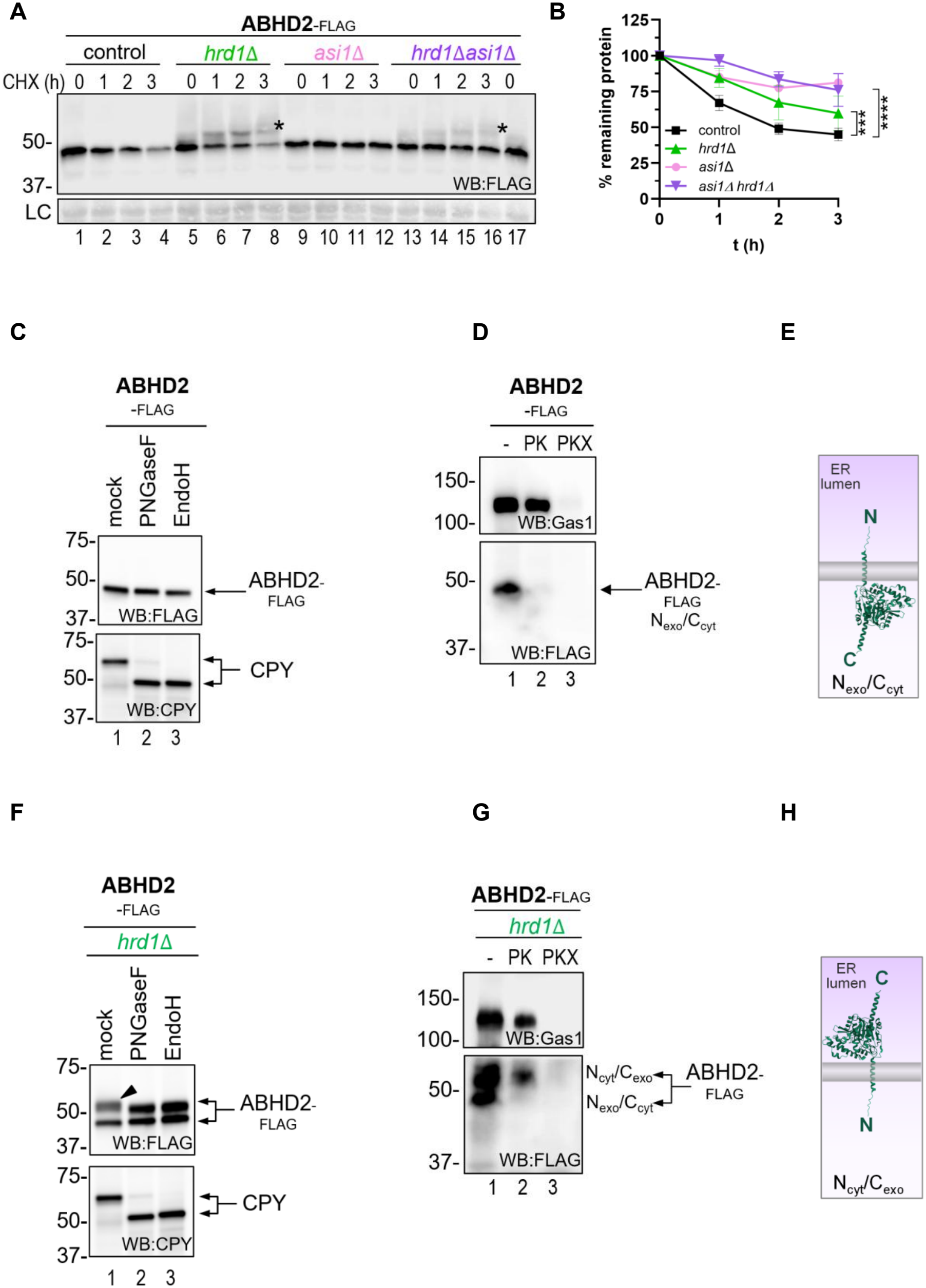
Hrd1- and Asi-dependent ERAD degrade ABHD2 with different membrane topologies. (**A**) Control cells and cells carrying single or combined deletions of the genes encoding Hrd1 and Asi1, all expressing FLAG-tagged ABHD2, were subjected to CHX shut-off experiments. Cells were lysed at indicated time points after application of CHX, and remaining ABHD2-FLAG was measured by SDS-PAGE and WB with antibodies against FLAG. Membrane staining with Ponceau served as loading control (LC). The asterisks indicate the accumulation of ABHD2 with increased MW. (**B**) Quantification of results from the experiments shown in (A). (**C**) Lysates from cells expressing plasmid-encoded FLAG-tagged ABHD2 were either mock-treated or incubated with either PNGase F or Endo H, prior to SDS-PAGE and WB with antibodies against FLAG (upper panel) or endogenous CPY (lower panel). N-glycosylated and de-glycosylated CPY are indicated with arrows. (**D**) Microsomal membranes isolated from cells expressing FLAG-tagged ABHD2 were mock-treated or incubated with proteinase K (PK) or proteinase K and detergent (PKX), followed by SDS-PAGE and WB with antibodies against endogenous Gas1 (upper panel) or FLAG (lower panel). (**E**) Schematic of ABHD2 inserted into the ER membrane (gray bar) with N_exo_/C_cyt_ topology: the N-terminus in the ER lumen and the C-terminal globular domain in the cytosol. A single TM helix spans the membrane. N and C mark the termini. (**F**) Cells carrying the *HRD1* deletion and expressing plasmid-encoded FLAG-tagged ABHD2 were first incubated with CHX for 3h to accumulate the ABHD2 fraction with higher MW followed by processing of cells like in (C). ABHD2 populations with higher and lower MWs as well as N-glycosylated and de-glycosylated CPY are indicated with arrows. The arrowhead indicates a subpopulation of ABHD2 with higher MW that migrates faster after PNGase F or Endo H treatment. (**G**) Microsomal membranes isolated from cells carrying the *HRD1* deletion and expressing FLAG-tagged ABHD2 were first incubated with CHX for 3h to accumulate the ABHD2 fraction with higher MW followed by processing of cells like in (D) followed by SDS-PAGE and WB with antibodies against endogenous Gas1 (upper panel) or FLAG (lower panel). (**H**) Schematic of ABHD2 inserted into the ER membrane (gray bar) in N_cyt_/C_exo_ topology: the N-terminus faces the cytosol, and the C-terminal globular domain is in the ER lumen. A single TM helix spans the membrane. N and C mark the termini. Protein structures in (E) and (H) are shown for illustration only and were generated with AlphaFold3. Data information: Number of experiments (n) signifies biological replicates. Error bars in graphs represent standard deviation from mean. Statistical significance for all experiments involving degradation rates was calculated using two-way ANOVA (alpha = 0.05) with Šidák’s correction for multiple comparisons, obtaining the following p-values. (B): control: n=8, *hrd1Δ*: n=5, *asi1Δ*: n=5, *hrd1Δasi1Δ*: n=4 , p_control, *hrd1Δ*_=0,0004, p_control, *asi1Δ*_<0,0001, p_control, *hrd1Δasi1Δ*_<0,0001; ***=p<0.001, ****=p<0.0001.

Based on the different phenotypes produced in *hrd1Δ* and *asi1Δ* cells and given that known substrates of the Asi complex lack large ER-luminal domains, we hypothesised that ABHD2 inserts into the ER membrane in two alternative topologies, with its orientation determining which degradation pathway it is targeted to. In this model, the N_exo_/C_cyt_ topology, in which the large C-terminal domain faces the cytosol, would target ABHD2 for degradation by the Asi complex and would result in relatively slow degradation. In contrast, the N_cyt_/C_exo_ topology, with the large C-terminal domain exposed to the ER lumen, would direct ABHD2 to Hrd1-dependent ERAD, consistent with the established role of this pathway in the degradation of membrane proteins containing large ER-luminal domains. Being degraded faster, this fraction would become detectable as a higher-MW species only when the Hrd1 pathway is blocked. To directly assess whether ABHD2 adopts alternative membrane topologies, we first examined its N-glycosylation status. ABHD2 contains a single consensus site for N-linked glycosylation within its C-terminal domain. Glycosylation at this site would be expected to increase the apparent MW of ABHD2 by approximately 1.5–2 kDa. Conversely, treatment of cell lysates with N-glycosidases such as PNGase F or Endo H would be expected to reverse this shift, resulting in a corresponding decrease in the apparent MW of ABHD2. However, no change in the apparent MW of ABHD2 was observed following treatment with either glycosidase, in contrast to the ER luminal protein CPY, which contains four N-glycosylation sites and served as a control (Fig. 2C). These results are consistent with the bulk of ABHD2 being present with an N_exo_/C_cyt_ topology at steady state, with its single potential glycosylation site facing the cytosol. To test this directly, we performed a protease protection assay using isolated yeast microsomes. Whereas ABHD2 was readily digested by proteinase K in the absence of detergent, the ER luminal protein Gas1 was protected from proteolysis unless detergent was added (Fig. 2D). This indicates that the C-terminal FLAG epitope of the bulk of ABHD2 is exposed to the cytosol, supporting a predominant N_exo_/C_cyt_ topology at steady state (Fig. 2E). We performed the same assays with ABHD2 expressed in *hrd1Δ* cells. To enrich the higher MW population, we incubated cells with CHX for 3 hours (h) prior to analysis. Treatment of cell lysate with either PNGase F or Endo H resulted in a partial compaction of the higher-MW band, consistent with the presence of a single N-glycan in this fraction and an N_cyt_/C_exo_ topology of the protein (Fig. 2F, compare lanes 1-3, arrow). Because the higher- and lower-MW bands did not collapse into a single species after glycosidase treatment, most of the MW difference must arise from a modification other than N-glycosylation. The protease protection assay showed that only the band with lower MW is sensitive to protease in the absence of detergent whereas the band with higher MW is protected under the same conditions, consistent with the N_cyt_/C_exo_ topology (Fig. 2G and 2H). Taken together, these results indicate that human ABHD2 can adopt two distinct membrane topologies in the yeast ER and suggest that each topology directs the protein to a different ERAD pathway.

### ABHD2 inserted in N_cyt_/C_exo_ topology undergoes O-mannosylation

Certain secretory proteins and ERAD substrates undergo O-mannosylation on ER luminal domains by canonical or non-canonical protein O-mannosyltransferases, which often generates a ladder of higher-MW species (Vashist et al., 2001; Hirayama et al., 2008; Lemus et al., 2026). The higher MW species seen with ABHD2 in N_cyt_/C_exo_ topology could be indicative of such a modification. To test for mannose residues on ABHD2, we first performed binding assays with lysates from *hrd1Δ* cells using mannose-specific lectin concanavalin A (ConA) coupled to beads. The control protein Gas1 could be readily precipitated with ConA from non-treated cell lysate (Fig. 3A, upper panel, lanes 1 and 2). The same was observed after pre-treatment of the cell lysate with PNGase F for the removal of all its N-glycans, resulting in a pronounced drop in MW (Fig. 3A, upper panel, lanes 3 and 4). Binding of Gas1 to ConA after removal of its N-glycans is due to additional O-mannosylation of the protein (Hirayama et al., 2008). Using the same lysates, we observed that the ABHD2 species with higher MW, indicative of N_cyt_/C_exo_ topology, could be precipitated with ConA (Fig. 3A, lower panel, lanes 1 and 2). Treatment with PNGase F produced only a minor shift in the MW of this fraction, as observed previously. However, this fraction could still be precipitated with ConA (Fig. 3A, lower panel, lanes 3 and 4). These results are consistent with ABHD2 undergoing O-mannosylation at its luminal domain. To further investigate this, we treated cell lysates with jack bean α-mannosidase, which cleaves most α-mannosidic linkages. Indeed, the higher MW species generated in the *hrd1*Δ cells disappeared after enzyme treatment, indicating the presence of α-linked mannoses (Fig. 3B, asterisks). Finally, we addressed O-mannosylation of ABHD2 genetically. We performed a CHX chase experiment using *hrd1Δ* cells and the triple-deletion mutant *hrd1Δpmt1Δpmt2Δ*, which lacks the two major canonical protein O-mannosyltransferases. The appearance of ABHD2 species with higher MW was strongly reduced in this mutant, consistent with ABHD2 undergoing protein O-mannosylation (Fig. 3C, compare lanes 4 and 8, asterisk and arrow).

**Figure 3.**
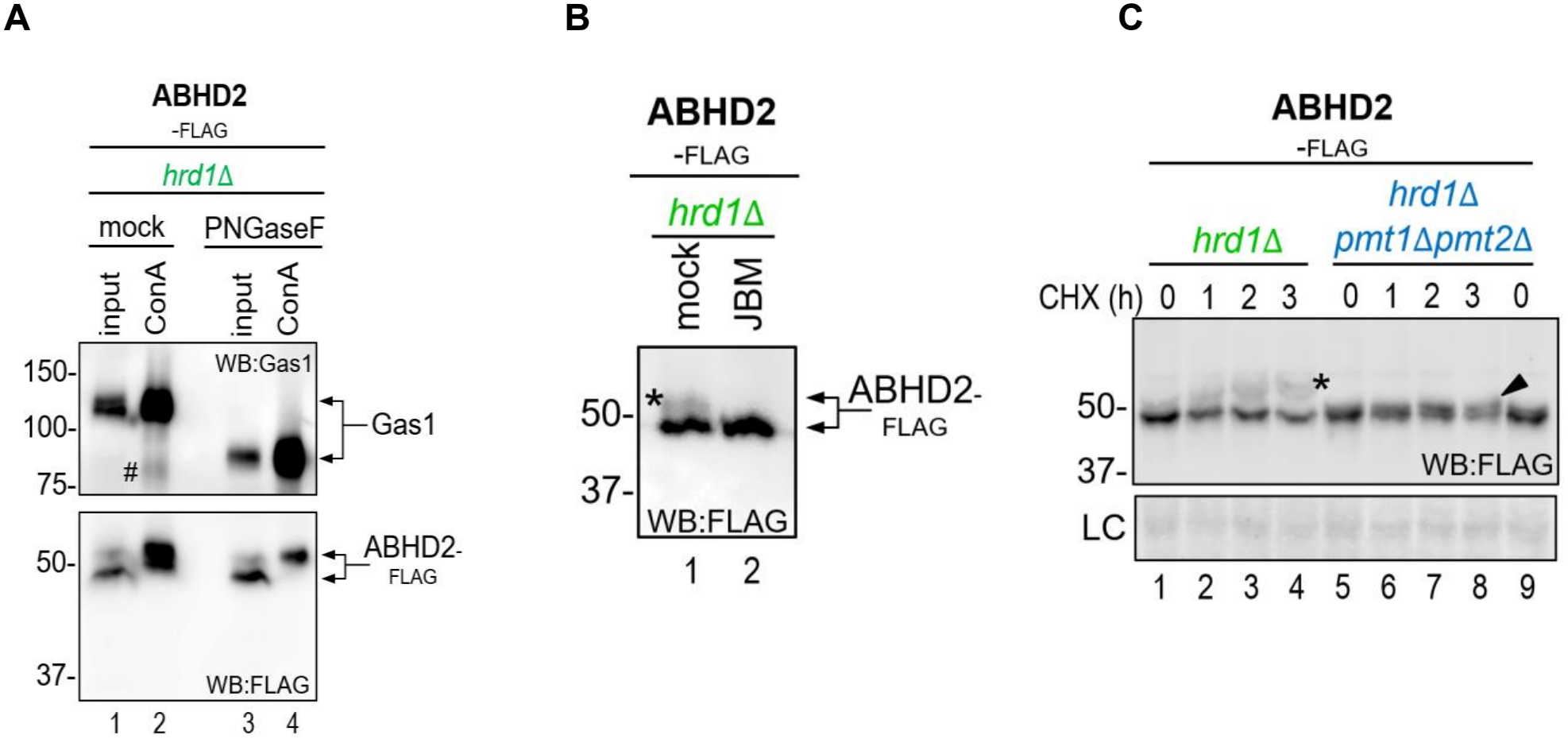
ABHD2 inserted in N_cyt_/C_exo_ topology undergoes O-mannosylation. (**A**) Cells carrying the *HRD1* deletion and expressing plasmid-encoded FLAG-tagged ABHD2 were first incubated with CHX for 3h to accumulate the ABHD2 fraction with higher MW. Cells were lysed and lysates either mock-treated or incubated with PNGase F. A fraction was removed and treated as “input” and the remaining lysate was incubated with concanavalin A– Sepharose beads (ConA) to precipitate mannose-containing proteins. Analysis was performed by SDS-PAGE and WB with antibodies against endogenous Gas1 (upper panel) or FLAG (lower panel). ABHD2 populations with higher and lower MWs as well as N-glycosylated and de-N-glycosylated Gas1 are indicated with arrows. The hashtag indicates a degradation product. (**B**) Cells carrying the *HRD1* deletion and expressing plasmid-encoded FLAG-tagged ABHD2 were first incubated with CHX for 3h to accumulate the ABHD2 fraction with higher MW. Cells were lysed, and the lysate was incubated either with only solvent (mock) or with jack bean α-mannosidase (JBM), followed by WB analysis. The asterisk indicates the visible band with higher MW that is sensitive to mannosidase treatment. (**C**) Cells carrying the indicated single or combined deletions were transformed with a plasmid encoding FLAG-tagged ABHD2 and subjected to CHX shut-off experiments. Cells were lysed at indicated time points after application of CHX and analysed by SDS-PAGE and WB with antibodies against FLAG. Membrane staining with Ponceau served as loading control (LC). The asterisk indicates the visible bands with higher MW. In the triple mutant, the increase in MW is drastically reduced, indicated by an arrowhead.

### Topology-dependent shifts in ABHD2 ERAD pathway usage

ABHD2 may insert into the membrane in different orientations depending on several intrinsic factors, including TMD length, the distribution of flanking charges, and the folding properties of the flanking domains (Goder and Spiess, 2003). With respect to flanking charges, the net charge difference across the ABHD2 TMD (C-terminal minus N-terminal flank) is small (+1 if the N-terminus is acetylated and 0 if it is unacetylated). This predicts a slight bias towards the Nₑₓₒ/C_cyt_ orientation in the acetylated form and no charge-based topological preference in the unacetylated form (Hartmann et al., 1989; Wu and Hegde, 2026).

Our finding that ABHD2 inserts with mixed topologies therefore suggested that we could manipulate its orientation by altering the charge difference between the two regions flanking its TMD. This approach allowed us to test whether ABHD2 topology determines which ERAD pathway targets it. To this end, we mutated four N-terminal amino acids, thereby introducing a flanking charge difference of -4 (Fig. 4A, red residues and arrows). According to the positive-inside rule, the resulting construct, ABHD2-3R1K, is predicted to insert predominantly in the N_cyt_/C_exo_ topology. Protease protection experiments showed that, unlike the ER membrane protein Sey1, which contains a large cytoplasmic domain, ABHD2-3R1K was protected from protease digestion in the absence of detergent. This is consistent with its insertion into the membrane in an N_cyt_/C_exo_ topology, with its C-terminal domain in the ER lumen (Fig. 4B and 4C). Expression of this construct in control cells and cells defective in either the Hrd1 or Asi pathway revealed that ABHD2-3R1K is still an ERAD substrate and its degradation is exclusively dependent on Hrd1 (Fig. 4D and 4E). Together, these findings indicate that the membrane topology of ABHD2 determines which ERAD pathway mediates its degradation in yeast, with the N_exo_/C_cyt_ orientation targeting it for degradation by the Asi complex and the N_cyt_/C_exo_ orientation by the Hrd1 complex (Fig. 4F).

**Figure 4.**
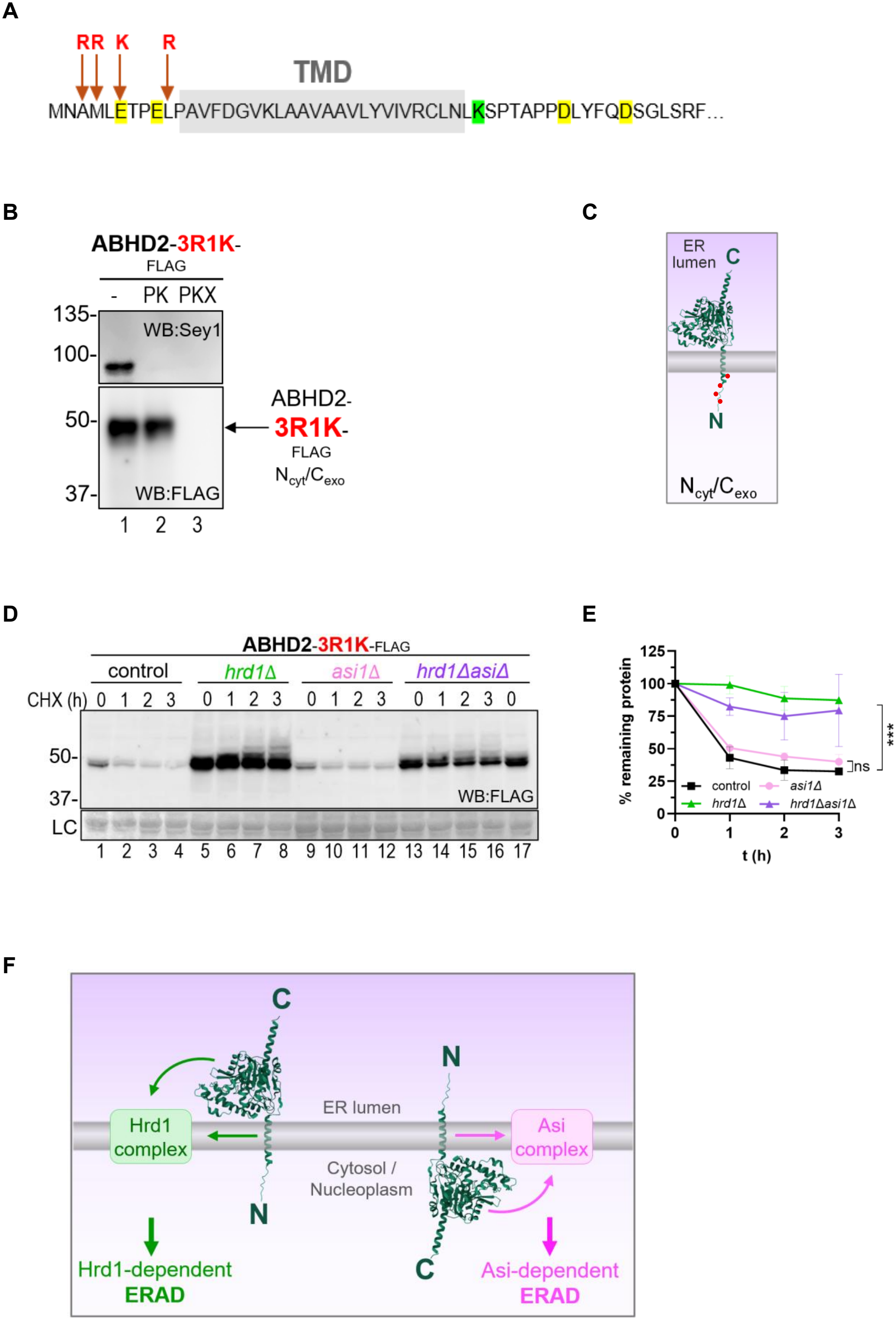
Topology-dependent shifts in ABHD2 ERAD pathway usage. (**A**) Schematic representation of the N-terminal region of ABHD2, including its presumed TMD. Amino acids are indicated using the single-letter code, and the presumed TMD is shown as a grey box. Negatively and positively charged amino acids within the flanking regions of the TMD (±15 amino acids) are highlighted in yellow and green, respectively. Amino acids substituted in the ABHD2-3R1K-FLAG construct are indicated in red. (**B**) Microsomal membranes isolated from cells expressing ABHD2-3R1K-FLAG were mock-treated or incubated with proteinase K (PK) or proteinase K and detergent (PKX), followed by SDS-PAGE and WB with antibodies against endogenous Sey1 (upper panel) or FLAG (lower panel). (**C**) Schematic of ABHD2 inserted into the ER membrane (gray bar) in N_cyt_/C_exo_ topology: the N-terminus faces the cytosol, and the C-terminal globular domain is in the ER lumen. A single TM helix spans the membrane. N and C mark the termini. Red dots (•) represent the positive charges. Protein structure is shown for illustration only and was generated with AlphaFold3. (**D**)Control cells and cells carrying single or combined deletions of the genes encoding Hrd1 and Asi1, all expressing ABHD2-3R1K-FLAG, were subjected to CHX shut-off experiments. Cells were lysed at indicated time points after application of CHX, and remaining ABHD2-3R1K-FLAG was measured by SDS-PAGE and WB with antibodies against FLAG. Membrane staining with Ponceau served as loading control (LC). (**E**) Quantification of results from the experiments shown in (D). (**F**) Schematic representation illustrating the topology-dependent shifts in ABHD2 ERAD pathway usage. The AlphaFold3-predicted structure of ABHD2 is shown with its TMD embedded in the ER membrane (gray bar), adopting either an N_cyt_/C_exo_ topology (left) or an N_exo_/C_cyt_ topology (right). When the C-terminal globular domain faces the ER lumen, ABHD2 is targeted for degradation by the Hrd1 complex (green); when it faces the cytosol/nucleoplasm, ABHD2 is degraded in an Asi complex-dependent manner (magenta). "N" and "C" indicate the N- and C-termini, respectively. Arrows indicate the ERAD ligase complex engaged by each topology. Data information: Number of experiments (n) signifies biological replicates. Error bars in graphs represent standard deviation from mean. Statistical significance for all experiments involving degradation rates was calculated using two-way ANOVA (alpha = 0.05) with Šidák’s correction for multiple comparisons, obtaining the following p-values. (D): control: n=2, *hrd1Δ*: n=3, *asi1Δ*: n=2, *hrd1Δasi1Δ*: n=3 ; p_control, *hrd1Δ*_=0,0001, p_control, *asi1Δ*_=0,9997, p_control, *hrd1Δasi1Δ*_=0,0009; n.s.=not significant; ***=p<0.001.

## Discussion

Here we show that human ABHD2, heterologously expressed in yeast, is an ERAD substrate. Unexpectedly, its degradation was independent of Doa10, unlike in human cells, where ABHD2 is degraded by the orthologous MARCHF6 (Liu et al., 2026; Nguyen et al., 2026). Instead, ABHD2 is degraded by the Asi and Hrd1 complexes in yeast. This dual requirement reflects our observation that ABHD2 adopts two alternative orientations in the yeast ER membrane: an N_exo_/C_cyt_ topology, in which its large C-terminal domain faces the cytosol, and an N_cyt_/C_exo_ topology, in which this domain is exposed to the ER lumen. These two populations are independently targeted by the Asi and Hrd1 complexes, respectively. To test whether membrane orientation dictates the degradation pathway, we altered the charge distribution flanking the ABHD2 TMD. The resulting ABHD2 variant, which adopts the N_cyt_/C_exo_ topology, was degraded exclusively through the Hrd1 pathway. These experiments rely on the heterologous expression of a human protein and the weak flanking charge asymmetry of its TMD may account for its dual membrane topology in the yeast ER.

In mammalian cells, ABHD2 has been assumed to adopt an N_cyt_/C_exo_ topology, whereas a recent topology prediction indicates the opposite orientation (N_exo_/C_cyt_). (Wu and Hegde, 2026). However, neither topology has been verified experimentally. In yeast, the bulk of the protein adopts the predicted orientation, with the assumed topology present as a minor population. Our data raise the possibility that ABHD2 also adopts dual topology in mammalian cells and that the MARCHF6-sensitive population is in the N_exo_/C_cyt_ orientation. The observation that the N_exo_/C_cyt_ orientation of ABHD2 in yeast is not degraded by Doa10, the orthologue of MARCHF6, but by the Asi complex, is noteworthy. One possible explanation is the absence of a TXNDC15 orthologue in yeast. TXNDC15 is required for MARCHF6-dependent degradation of ABHD2 and has been reported to promote MARCHF6-mediated ubiquitination of substrates that present soluble domains to the cytosol, while shielding substrates with globular luminal domains from the same ligase. On that logic, the ABHD2 population degraded by MARCHF6 in human cells would be the one exposing its C-terminal hydrolase domain to the cytosol, the N_exo_/C_cyt_ orientation we define here (Liu et al., 2026; Nguyen et al., 2026).

Our data build on earlier observations linking variations in membrane protein insertion patterns with different ERAD pathways. The putative Doa10 substrate Deg1-Sec62, a chimeric membrane protein with two predicted TMDs and cytoplasmic tails, was surprisingly routed to Hrd1-dependent ERAD (Rubenstein et al., 2012). However, detectable glycosylation revealed that part of its N-terminal domain, initially thought to be cytoplasmic, was in fact translocated into the ER lumen. When translocation of this domain was inhibited by mutations that prevented Sec62 from binding to its natural interaction partner and translocon subunit Sec63, Deg1-Sec62 was instead targeted to Doa10-dependent ERAD (Rubenstein et al., 2012). In that system, however, it remained unclear whether the Hrd1-dependent substrate represented a stalled translocation intermediate and whether the differential ERAD pathway dependence reflected insertion with either two or four TMDs, without a change in membrane orientation of the protein. For ABHD2 the polypeptide is unchanged and the number of TMDs is fixed, so the switch in pathway can be attributed to orientation alone.

Interestingly, Hrd1-dependent degradation of ABHD2 is independent of Yos9. We speculate that the single N-glycan in the C-terminal domain of ABHD2 does not undergo the processing required to generate a Yos9-recognisable degradation signal, possibly because this domain is not globally misfolded. ABHD2 could instead be recognised through other determinants, such as Hrd3-dependent features of its luminal domain or its TMD.

In addition to N-glycosylation, we found that the Hrd1-targeted population of ABHD2 undergoes O-mannosylation. O-mannosylation is an established modification of ER-luminal protein domains and has been implicated in the quality control and degradation of aberrant proteins (Harty et al., 2001; Vashist et al., 2001; Vashist and Ng, 2004; Hirayama et al., 2008; Rubenstein et al., 2012; Xu et al., 2013; Lemus et al., 2026; Lemus and Goder, 2026). Whether this modification actively promotes degradation of ABHD2 or simply reflects the exposure of its C-terminal domain to the ER lumen remains to be determined.

The degradation of ABHD2 through two independent, topology-dependent ERAD pathways in yeast provides a tractable experimental system for addressing open key questions about how substrate TMDs are recognized by the Asi and Hrd1 complexes, respectively, and how these recognition mechanisms might differ (Sato et al., 2009; Natarajan et al., 2020; Sergejevs and Carvalho, 2025). Notably, the single TMD of ABHD2 contains several charged residues that are candidates for mediating the formation of heteromeric complexes in mammalian cells or, alternatively, for acting as potential degrons when ABHD2 remains orphan. Systematic analyses of the contributions of individual TMD residues to the degradation of ABHD2 variants with different membrane topologies will provide insight into the substrate recognition mechanisms employed by the two ERAD machineries. A related question is where these events take place. Since the Asi complex is concentrated at the inner nuclear membrane, degradation of the Asi-dependent population implies that it reaches this ER subdomain and what governs that access remains to be established.

In summary, our findings link the membrane orientation of a single-pass substrate to the choice of ERAD pathway and show that two machineries can act on the same polypeptide inserted in opposite orientations. The likely distinct recognition mechanisms employed by Asi- and Hrd1-dependent ERAD may thus ensure the efficient degradation of ABHD2 despite its heterogeneous membrane integration. More broadly, they suggest that distinct ERAD branches can act complementarily on topologically heterogeneous populations of a membrane protein.

## Acknowledgements

We thank T. Williams for critical reading of the manuscript and many helpful comments. H. Handa for scientific advice, and all members of the Carvalho lab for support and insightful discussions. We are particularly grateful to V. Goder for strains, reagents, and valuable scientific advice and ideas. L.L. was supported by the EMBO Scientific Exchange Grant (11267) for a research visit to the laboratory of Pedro Carvalho at the Sir William Dunn School of Pathology, University of Oxford, UK. P.C. was supported by an investigator award from The Wellcome Trust (202642/Z/16/Z).

## Author contributions

L.L. and P.C. designed experiments. L.L. conducted experiments. L.L. and P.C. evaluated data, wrote and edited the manuscript.

## Material and Methods

### Plasmids used in this study

A detailed list of plasmids used in this study is found in supplementary Table S1. All constructs used in this study were expressed from centromeric plasmids. Constructs for the expression of wild-type and the charge-altered variant of human ABHD2 were generated by standard PCR-based cloning and subsequent site-directed mutagenesis using human *ABHD2* cDNA followed by insertion into a pRS415-based vector containing the *TDH3* promoter and a C-terminal 3xFLAG tag. All constructs have been verified by sequencing.

### Yeast strains used in this study

All experiments were performed using common laboratory yeast strains constructed in a BY (MATa/α his3Δ1/his3Δ1 leu2Δ0/leu2Δ0 LYS2/lys2Δ0 met15Δ0/MET15 ura3Δ0/ura3Δ0) and W303 (MATa leu2-3,112 trp1-1 can1-100 ura3-1 ade2-1 his3-11,15) background. A detailed list of yeast strains used in this study is found in supplementary Table S2.

### Cycloheximide (CHX) shut-off experiments

The experiments started with exponentially growing cells at 30 °C in a synthetic medium with an absorbance at 600 nm between 0.5 and 0.8. Translation was stopped by addition of CHX to a final concentration of 200 μg/ml. Equal volume aliquots of cell culture were removed at indicated time points and moved to ice. Cells were pelleted, resuspended in 500 μl cold 150 mM NaOH and left on ice for five minutes, centrifuged and lysed by adding sample buffer containing 2% SDS and heating to 65 °C for 10 min.

### SDS-PAGE and Western blotting

Samples were analyzed by standard SDS-PAGE followed by Western blotting using the indicated primary antibodies, peroxidase-coupled secondary antibodies (Roche) and Enhanced Chemiluminescence (ECL, Thermo Fisher Scientific) as substrate. Images were taken with a LICOR imaging system and bands were quantified using Image Studio software (LICOR). For time course experiments, significance was calculated using two-way ANOVA with Šidák’s correction for multiple comparisons. All statistical analyses were performed in GraphPad Prism 10 software.

### Protease protection assay

50 OD log phase cells were washed, resuspended in 3 ml 10 mM Tris pH 7.5, 10 mM DTT and incubated for 20 minutes at room temperature on a shaker. Cells were spun down and resuspended in 3 ml Spheroplasting buffer (20 mM Tris pH 7.5, 1.2 M Sorbitol, 100 mM NaCl, 1 mM DTT). 30 ml of freshly prepared 20T Zymolase solution (100 mg/ml in 20 mM Tris pH 7.5) was added and cells were left at room temperature on a shaker for 30 minutes.

Spheroplasts were spun down and resuspended in a 3 ml cold lysis buffer (20 mM Tris pH 7.5, 100 mM Sorbitol, 100 mM NaCl, 1 mM DTT) and lysed by douncing on ice. The lysate was centrifuged at 1000 x g in the cold for 5 minutes and the supernatant was transferred and divided into three equal fractions. The first fraction was treated with protease inhibitor cocktail (Roche), the second fraction was treated with 200 ug/ml Proteinase K (Sigma) and the third fraction was treated with 200 ug/ml Proteinase K in presence of 1% Triton X-100. All fractions were left on ice for 45 minutes. Trichloroacetic acid (TCA) was added to all fractions to a final of 50% v/v to precipitate proteins, mixed and left on ice for 15 minutes. Samples were centrifuged for 20 minutes at 14000 x g, washed twice with acetone and pellets were dissolved by heating in SDS sample buffer prior to SDS-PAGE.

### Experiments using the proteasome inhibitor MG132

To assess the sensitivity of ABHD2-FLAG degradation to the proteasome inhibitor MG132, cells carrying the *pdr5Δ* deletion were used. Exponentially growing cells cultured at 30° C in synthetic medium (OD₆₀₀ = 0.8) were treated simultaneously with 200 µg/mL CHX and 50 µM MG132 (Sigma), dissolved in DMSO, or with DMSO alone. Aliquots were collected at the indicated time points, and cells were processed as described for the CHX shut-off experiments.

### Experiments using PNGase F and Endo H

Exponentially growing cells were lysed in ice-cold phosphate-buffered saline (PBS, pH 7.4) supplemented with a protease inhibitor cocktail (Roche), using a FastPrep homogenizer (MP Biomedicals) in combination with glass beads. SDS was added to the lysate to a final concentration of 0.5%, followed by incubation at 95 °C for 10 min. Samples were briefly vortexed and transferred to fresh tubes. Prior to the addition of PNGase F or Endo H (New England Biolabs), the corresponding reaction buffers (G3 or G7, respectively) and NP-40 (New England Biolabs) were added according to the manufacturer’s instructions. Lysates supplemented with either PNGase F or Endo H, as well as untreated control lysates, were incubated for 2 h at 37 °C. Reactions were terminated by adding sample buffer containing 2% SDS, followed by incubation at 65 °C for 20 min.

### Experiments using α-Mannosidase from Canavalia ensiformis (jack bean)

The reaction was performed according to the manufacturer’s instructions. In brief, cells were pelleted, washed and resuspended in sodium acetate buffer pH 4.5, together with 2 mM ZnCl_2_ and protease inhibitor cocktail (Roche). Cells were lysed using glass beads and bead beating with a FastPrep homogenizer (MP Biomedicals). The lysate was transferred and SDS was added to a final concentration of 0.5%. Lysate was heated to 95 °C for 10 min, vortexed briefly and transferred to a new tube. NP-40 was added to a final concentration of 1% and the sample was split into two equal parts. 5 μl of a 3 M ammonium sulfate solution containing jack bean α-Mannosidase (SIGMA) was added to one sample and the same amount of 3 M ammonium sulfate to the control sample. Samples were incubated at 37 °C for 4h, with stirring at 500 rpm. The reaction was terminated with the addition of sample buffer containing 2% SDS and heating to 65 °C for 20 minutes.

### Precipitation of glycosylated protein with ConA-Sepharose

Exponentially growing cells were pelleted, moved to ice and resuspended in 1ml 150mM NaOH, left for 5 minutes on ice and pelleted. For lysis, cells were resuspended in 150μl phosphate buffered saline pH 7.4, containing protease inhibitor cocktail (Roche), 2% SDS and 10mM dithiothreitol (DTT) and incubated at 95°C for 10 min. Cells were briefly vortexed and pelleted, and the supernatant was transferred to a fresh tube. An aliquot of the supernatant was reserved as the input sample. The remaining supernatant was mixed with 1250 µL of phosphate-buffered saline (pH 7.4) containing a protease inhibitor cocktail (Roche), along with 100 µL of washed concanavalin A–Sepharose beads (Amersham) and 1% bovine serum albumin (BSA). The lysate was incubated with rotation at 4 °C for 3h. The beads were pelleted and washed four times with phosphate-buffered saline (pH 7.4) containing a protease inhibitor cocktail (Roche) and 0.1% SDS. Bound material was eluted by heating the beads in sample buffer containing 2% SDS at 65 °C for 20 min.

## Abbreviations

ERAD: endoplasmic reticulum-associated degradation
PMTs: protein O-mannosyltransferases
TMD: transmembrane domain.

